# Soil moisture affects plant reproductive fitness via effects on physiology, morphology, and phenology

**DOI:** 10.64898/2026.12.09.772356

**Authors:** Elsa Godtfredsen, Orly Lindner, Amy Iler

## Abstract

Water is a vital component of plant structure and is also key to plant function. Water availability can alter plant physiology, morphology, and reproductive effort and therefore, reproductive fitness. Drought conditions are increasing in frequency due to climate change, making the investigation of both the mechanisms and consequences of water availability on plant processes vital to understand. We conducted a precipitation reduction experiment in the field over three years to illuminate the direct and indirect impacts of water availability on plant reproductive fitness in the subalpine perennial herb, *Linum lewisii*. We used a piecewise SEM to reveal the pathways by which variation in soil moisture across years and treatments impacted plant reproductive fitness. Soil moisture during flowering indirectly impacted seed set through its effects on physiology, plant size and reproductive effort; lower soil moisture resulted in lower stomatal conductance, reduced plant size, delayed peak flowering timing, fewer flowers, a shorter duration of flowering and lower seed set. Therefore, our study reveals that water availability has cascading effects on reproductive fitness through its effects on physiology, morphology, reproductive timing and reproductive effort. Our results are an example of how considering a multitude of plant processes (physiology, morphology, and reproduction) can form a more complete picture of plant response to environmental stress.

## INTRODUCTION

Water is a key component of plant structure and function. While there is a plethora of research on the effects of water availability on plant reproductive fitness (Foulds, 1978; Gallagher and Campbell, 2017; Descamps et al., 2021; Kuppler and Kotowska, 2021), the ecological *mechanisms* of how water limitation alters plant reproduction are often unclear. It is challenging to untangle whether soil moisture directly impacts plant reproduction due to lack of water or does so indirectly through plant strategies to mediate water loss. These strategies include changes in stomatal behavior (Aragón et al., 2008; Basu et al., 2016; Martin-StPaul et al., 2017), altered growth and morphology (Foulds, 1978; Jonas et al., 2008; Claeys and Inzé, 2013), or changes in phenology and flowering traits (Walker et al., 1995; Walter, 2020; Kuppler and Kotowska, 2021; Liu et al., 2022). These plant processes are rarely integrated into a single study in the field, and so the ecological mechanism of how water limitation impacts reproductive fitness in wild populations is often unclear. Climate change is increasing plant exposure to water limitation via higher temperatures and reduced precipitation (Cayan et al., 2010; Dai, 2013; Cook et al., 2014; IPCC, 2021). Thus, investigating the relationships between various plant processes and water availability is critical for understanding how plants will respond to rapid and continued climate change.

Plants can alter their reproductive effort, including various aspects of their floral display (number, size and reward amount of flowers) based on water availability, which can then impact their reproductive fitness. Reproduction is a costly endeavor for all plant species, but these costs can be intensified by the necessities of animal-mediated pollination (Mooney, 1972; Bronstein, 2001; Obeso, 2002). To sustain their mutualistic relationship with pollinators, animal-pollinated plants must maintain both floral attractants and floral rewards, which require large inputs of water and energy (Nobel, 1977; Southwick, 1984; Pyke, 1991; Galen et al., 1999; Whitney and Glover, 2007; Teixido and Valladares, 2014). The relatively high costs of floral attractants and rewards make these characteristics vulnerable to change under low resource conditions when plants, especially perennials, may allocate limited resources away from reproduction. The most common consequences of lower water availability are reductions in floral number, floral size and floral rewards, including both nectar and pollen (Caruso, 2006; Al-Ghzawi et al., 2009; Campbell and Wendlandt, 2013; Waser and Price, 2016; Gallagher and Campbell, 2017, 2021; Suni et al., 2020; Powers et al., 2022). Additionally, plants may change their reproductive phenology based on water availability, either accelerating or delaying flowering timing to reduce exposure to drought stress during reproduction (Heschel and Riginos, 2005; Caruso, 2006; Kenney et al., 2014). Altered reproductive phenology in turn could alter pollinator visitation and therefore affect plant reproductive fitness (Pleasants, 1981; Galen and Newport, 1987; Waser and Price, 2016; Campbell, 2019; Iler et al., 2021; Kuppler et al., 2021).

Plants can also change their physiology in response to limited water availability, which in turn can impact reproductive fitness. Plants use stomatal behavior to balance water loss and carbon gain, and stomatal closure is ultimately controlled by abscisic acid (ABA) (Schulze and Hall, 1982; Wilkinson and Davies, 2002; McDowell et al., 2008). Higher ABA concentrations result in closed stomata, which reduces stomatal conductance and water loss, but also alters carbon assimilation for photosynthesis, thereby changing water use efficiency (WUE, ratio of water loss to carbon gain) (Lawlor and Cornic, 2002; Tardieu et al., 2015; Campitelli et al., 2016). Therefore, stomatal closure in response to drought can result in carbon limitation, prompting decreased growth and limited reproduction (McDowell et al., 2008; McDowell and Sevanto, 2010). Different species exhibit different patterns of stomatal closure based on their life histories and drought tolerance (Kazan and Lyons, 2016; Salehi-Lisar and Bakhshayeshan-Agdam, 2016). Perennial and xeric adapted species often demonstrate a “drought tolerance” strategy, where plants decrease stomatal conductance to reduce water loss and therefore may sacrifice reproduction and growth to ensure survival (Caruso, 2006; McDowell et al., 2008; Campbell and Wendlandt, 2013).

Plants can also make morphological changes to help lower their water costs, but these changes can come at the cost of reproductive fitness. Morphological changes include producing shorter stems or smaller leaves to reduce transpirational area; but reduced leaf area alters carbon assimilation and energy production, both of which can impact reproductive fitness (Kriedemann, 1986; Euler et al., 2012; Claeys and Inzé, 2013). Reductions in growth-related morphological traits might also have consequences for plant reproduction independent of water costs, such as shorter flower stalks reducing attractiveness to pollinators (Caruso, 2006; Kuppler and Kotowska, 2021).

The majority of studies that assess how drought impacts floral characteristics have been conducted under laboratory conditions and often do not quantify drought stress or plant growth (Reviewed in Descamps et al., 2021; Kuppler and Kotowska, 2021). While lab studies provide important information about plant responses to water availability, it is vital to conduct studies in the field that integrate physiological, morphological and reproductive traits to understand the responses of wild populations. Additionally, the possible indirect pathways by which these different processes can impact each other and plant reproductive fitness are under investigated.

Here, we investigate the relationships among water availability, physiological drought stress, plant growth, floral characteristics, and phenology using a field experiment focusing on a subalpine perennial plant, *Linum lewisii*. Water availability was manipulated using a precipitation reduction experiment in the field over three field seasons with high interannual variation in precipitation. We ask: What are the direct and indirect pathways by which soil moisture impacts plant reproductive fitness? By incorporating a breadth of plant traits along physiological, morphological and reproductive axes, our field experiment allows us to illuminate the effects of water availability on multiple plant processes simultaneously.

## MATERIALS & METHODS

### Study site

This study was conducted at the Rocky Mountain Biological Laboratory (RMBL) (38.96° N, -106.99° W) at 2950 m elevation in the East River valley of the Southern Rocky Mountains. The experimental plots were located within a subalpine meadow that was dominated by perennial herbs, and common species included *Delphinium nuttallianum, Delphinium barbeyi*, *Hymenoxis hoopesii, Geum triflorum, Linum lewisii, Potentilla pulcherrima* and *Lupinus prunophilus.* The climate is characterized by permanent snowpack in the winter, with snowmelt in the spring serving as the main source of water for the early growing season (Inouye et al., 2025). Snowmelt timing is also a prominent phenological cue for plant flowering in this system (CaraDonna et al., 2014; Ogilvie et al., 2017; Powers et al., 2022). Summer precipitation typically follows a monsoon pattern, with dry periods occurring in June and more frequent precipitation in July and August (Inouye et al., 2025).

### Study species

*Linum lewisii (*Linaceae) is an iteroparous, perennial subalpine herb that primarily flowers from June to August in the subalpine sections of its range. Reproductive plants produce blue, actinomorphic flowers daily that open for 6–8 hours for pollination, followed by senescence later that same day (Addicott, 1977) (Figure 1). The daily lifespan of individual flowers is also impacted by the amount of wind and precipitation (Kearns and Inouye, 1994). *Linum lewissii* has an obligate outcrossing mating system and is pollinated by a variety of both bees and flies, including species from the Muscoid, Empididae, Syrphid, Bombyliid, and Nemotoceran groups, small *Bombus* species, and small bees from both the Halictidae and Andrenidae families (Kearns and Inouye, 1994; Faust and Iler, 2022).

**Figure 1.**
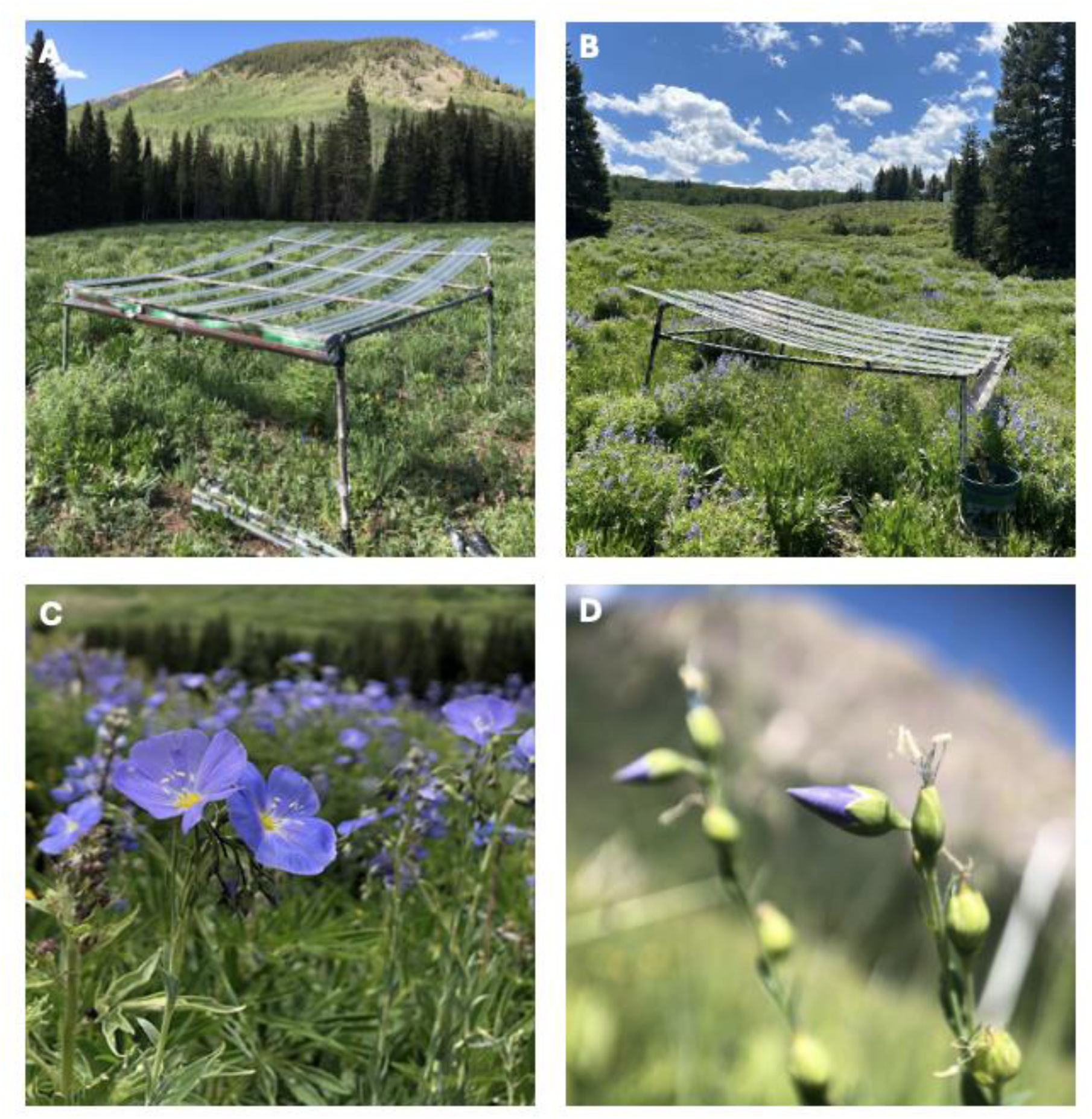
Pictures of rain out shelters and *Linum lewisii.* (A) Picture of deployed rain out shelter in the field with PVC pipe framework and corrugated plastic roof. (B) Picture of deployed rain out shelteer that highlights the angle of the roof which deposite water into the gutter and outputs it into the collection bucket. (C) Picture of the blooms of *L. lewisii.* (D) Picture of *L. lewisii* flower after petals have fallen off with flower bud that will open the next day.

### Experimental Design

The experiment consisted of a series of eight plots: four 2 m x 2 m rainout shelter plots and four 5 m x 5 m control plots, that were arranged in four paired treatment blocks in open meadow habitat. Plot site selection was done haphazardly in areas of the subalpine meadow where *L. lewisii* was present, with the requirement that paired plots be in close proximity to each other, have the same approximate slope, and exhibit a similar plant community composition. The pair (i.e., block) consisted of one rain reduction plot and one control plot. Each control plot contained three subplots (1.2 m width) with two walkways (0.7 m) interspersed between them, while rainout shelters were divided into two subplots (1 m width each). The difference in plot size between rainout and control plots is because control plots were established as part of an earlier snowmelt manipulation experiment (Godtfredsen, 2026; Knauf & Iler, in revision), then were later paired with rainout plots, which were restricted by the size of existing rainout shelters.

The rainout shelters were constructed using PVC pipe frames with clear corrugated plastic greenhouse roofing that covered approximately half the surface area of the plot and excluded approximately 50% of precipitation (Powers et al., 2022) (Figure 1). Shelters were open on all four sides, and previous studies have shown that the rain out shelter PVC frames (without roofs) did not significantly affect light levels, herbivory rates, or pollinator visitation rates to plants within the frames (Campbell and Wendlandt, 2013; Powers et al., 2022).

### Data Collection

We measured soil moisture twice per week, starting from snowmelt date in the spring (early to mid-May) until full fruit development date in August. We collected these data with a soil moisture meter (TDR 100, Aurora, IL USA) at six points (2 per subplot, 1.5 from the top and bottom of the plot) in the control plots and at four points (1 meter from each corner of plot) in the rainout shelter plots (due to their smaller size). We conducted soil moisture measurements in the morning (9 AM – 12 AM) to avoid daily evaporation interfering with weekly comparisons.

In the first year of the experiment (2022), 60 reproductive *L. lewisii* individuals were randomly selected across the four rainout shelter plots (20.75 ± 16.3 on average per plot), and 30 were randomly selected in the control plots (7.75 ± 0.5 on average per plot). Initially, the greater number of plants in the rainout shelters was to account for possible higher rates of mortality due to the treatment. As we saw very minimal mortality in either treatment during 2022, we reduced the number of monitored individuals in the rainout plots in 2023 to balance our sample size between treatments. For the two following years (2023, 2024) we conducted measurements on 30 *L. lewisii* individuals in each treatment that were evenly distributed across the plots (7.12 ± 1.8 on average per plot), which resulted in a total of 60 monitored individuals per year.

We measured the following traits for each tagged individual: (1) average stomatal conductance, (2) plant size at flowering, (3) number of days in flower, (4) peak flowering date, (5) flower number, (6) number of viable fruits and seeds per individual, (7) survival to the end of the season and subsequent year. We measured multiple metrics of plant size: number of stalks, the length of the largest leaf on the tallest stalk, and the height of the tallest flower stalk.

We assessed physiological drought stress by measuring stomatal conductance of each marked individual during flowering. Stomatal conductance was measured using a porometer (SC-1, Meter, Pullman, WA USA) (Turner, 1991) on a weekly basis for each flowering individual by removing four leaves off a marked stalk, forming them into a mat, and placing them in the porometer with abaxial side facing the sensor head cuvette (as is recommended for plants with small leaf size) (METER, 2021). Stomatal conductance is strongly affected by time of day, due to variations in light exposure and temperature, which in turn impact photosystem activity (Jarvis, 1997). To control for the influence of time of day on our values, we adjusted raw stomatal conductance by adding residuals from a linear model where stomatal conductance was regressed against time of day (Heschel and Riginos, 2005).

We measured multiple metrics of plant size: number of stalks, the length of the largest leaf on the tallest stalk, and the height of the tallest flower stalk. The timing and duration of flowering was measured by assessing all individuals three days a week. We recorded if a plant had open flowers and counted the number of open flowers. A plant was considered “flowering” when it had individual flowers available for pollination (pollen present or stigma receptive). From these data, we calculated the peak flowering date (weighted mean) and number of days the individual had open flowers (flowering duration).

To assess reproductive fitness, we collected a subset of fruits (∼1/4 of total) from each individual. Only viable fruits---those that were consistent in size, circular, light brown, and uneaten---were collected for seed counting. We only counted seeds that were likely to contain an embryo, which was assessed visually (non-concave and dark in color). These visual assessments were developed based on seed x-rays that reveal the presence of an embryo. From these fruit samples, we calculated the average number of viable seeds per fruit and estimated the total number of viable seeds produced per plant (seed set), by multiplying average seeds/fruit by the number of fruits.

### Soil moisture variation

We found that soil moisture varied more across years than between treatments (Table 1, Figure 2). While the precipitation exclusion shelters consistently reduced soil moisture in comparison with controls, soil moisture was only significantly reduced in the treatment compared to the control in a period of consistent and heavy rainfall in the flowering period of 2022 (Figure 2, Table 1). Due to a combination of interannual variability in rainfall and decreased soil moisture in the precipitation exclusion treatments, the experiment resulted in six unique moisture regimes (Year X Treatment) (See Appendix for details on specific precipitation seasonality). We therefore analyzed the effects of soil moisture as a continuous variable rather than precipitation treatment as a categorical variable.

**Figure 2.**
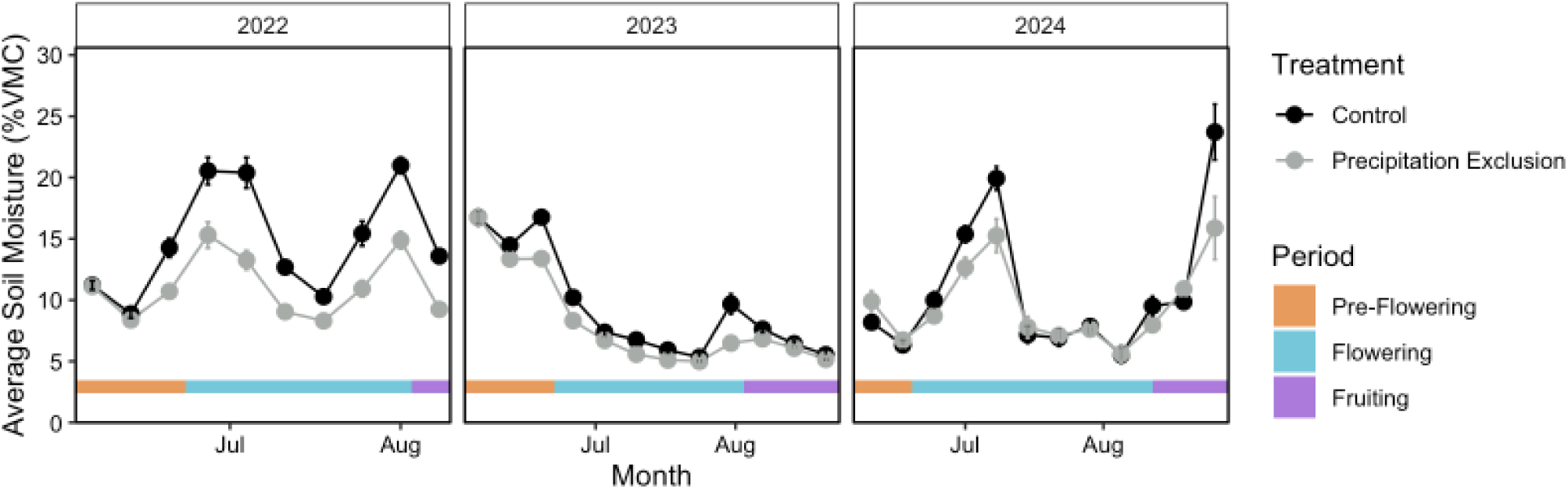
Soil moisture from both control (black) and precipitation exclusion (grey) treatments are shown for as weekly averages with SE error bars for each year (2022-2024). The colored bar below shows the phenological period.

**Table 1.**
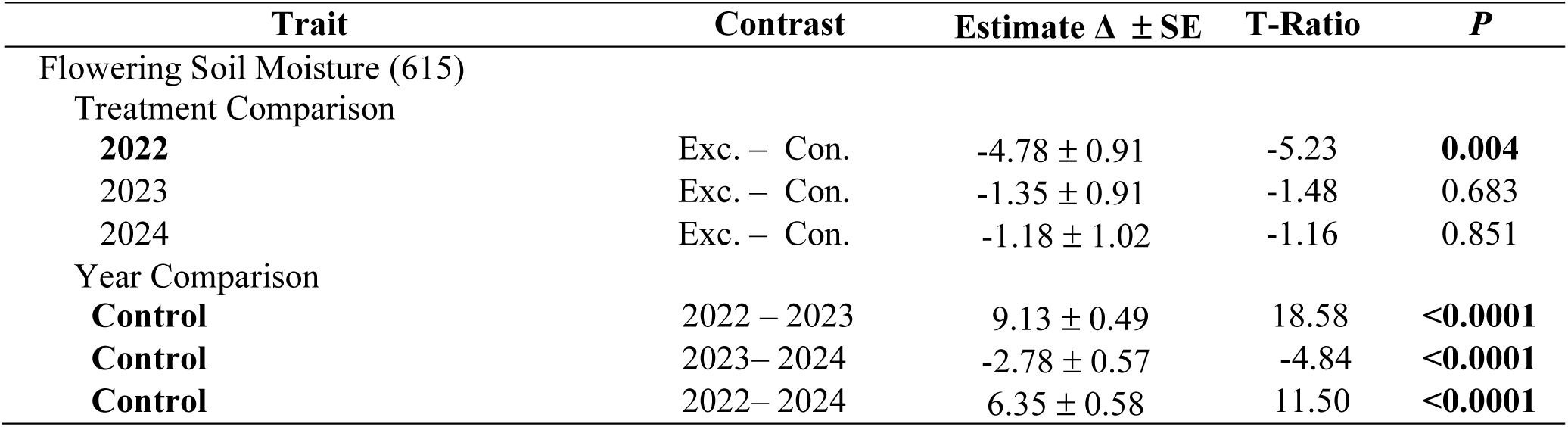
Estimated means for soil moisture are shown from LMM’s with year as an interactive effect with treatment (Exc = Precipitation Exclusion, Con. = Control). Each model included plot as a random effect. Sample size is shown in parenthesis.

### Data analysis

To uncover the direct and indirect effects of soil moisture on plant reproductive fitness and plant size, we used piecewise SEMs (Lefcheck, 2016). We chose to use piecewise SEM rather than traditional SEM (lavaan packedge) because the piecewise SEMs are more well suited for modeling our over-dispersed count data variables (flower number and seed set) and are preferable for smaller sample sizes (Shipley, 2000; Lefcheck, 2016; Mendes and Luskin, 2025). All models included plot and year as random intercepts and appropriate error families were used for different distributions of responses (Table S2).

We built a piecewise SEM to elucidate the relationship between soil moisture during flowering and plant reproductive fitness measured as seed set (# of viable seeds per plant), which is potentially mediated through reproductive, morphological and physiological traits. We acknowledge that plant reproductive fitness can be measured in a multitude of ways and that there are limitations to using seed set as a fitness metric, but it was the most comprehensive reproductive metric we could obtain to capture reproductive output in *L. lewisii* (Campbell et al., 2017). We used stalk height as the metric of plant size rather than number of stalks or leaf size due to its superior ability to predict other demographic vital rates in *L. lewisii* (Simpson & Iler, unpublished data). Soil moisture during flowering was used as the predictor since stomatal conductance was only measured during flowering, and flowering soil moisture was the most relevant predictor for the majority of plant traits ().

First, we constructed a full causal path model that included all biologically plausible pathways from soil moisture to seed set supported by the literature (responses included: stomatal conductance, plant size, peak flowering date, number of days in flower, flower number and seed set). This model was composed of 20 pathways (Figure S1, Table S1). We had sufficient sample size to support this number of paths based on the standard set by Grace, Scheiner & Schoolmaster (2003), where the ratio of total number of samples (167) to number of variables (20) should not fall below 5 (167/20 = 8.35) (Grace et al., 2003; Lefcheck, 2016).

Due to the large differences in the values of variables included in the model, all continuous predictors were scaled (scale function, base R), which also helped models to converge (Grueber et al., 2011). The scaling of predictors did not impact the effect sizes of pathways because effect sizes are already standardized in piecewise SEMs. We treated each plant individual as an experimental unit rather than summarizing at the sub-plot level (the level at which we have soil moisture). That being said, this only applies to the direct pathways with soil moisture (2 paths in the final model between soil moisture → stomatal conductance and soil moisture → # Days in Flower); all other variables were collected at the individual level. Although it would have been ideal to have soil moisture also at the individual scale, we were limited by the constraints of field labor, and we controlled for plot-level effects by including plot as a random intercept in all models.

We excluded all plant individuals with missing seed set data and individuals missing more than one trait value. Individuals with a single missing trait value were included because they were randomly distributed across other variables (*i.e.,* the NA values would not introduce systematic bias). To assess the overall fit for the full causal SEM model, tests of directed separation were conducted, and pathways with large p-values (> 0.1) were removed. Model fit was then re-assessed using the global fit metrics of Fischer’s C and its associated P-value to identify the most appropriate model (Shipley, 2000; Sikes et al., 2010; Lefcheck, 2016). The reduced model (12 pathways) had a lower Fischer’s C, the p-value was above 0.05, and the test of directed separation indicated there were no missing pathways; therefore, it was deemed the best fitting model.

We then reported standardized path coefficients (β*) from the best fit model to allow comparison of relative effect sizes. Following Cohen’s conventions, we interpreted standardized coefficients of 0.01-0.20 as weak, 0.2-0.5 as moderate, and 0.5 or greater as strong effects (Cohen 2013). Additionally, total indirect effects of each variable were calculated by multiplying coefficients along a path and then summing all indirect paths (Antiqueira et al., 2022). Total effects were calculated by summing total indirect and direct effects (Rodríguez-Hernández et al., 2021). All analyses were conducted in R (V4.4.2) (Therneau, 2024).

## RESULTS

Soil moisture during flowering indirectly mediates plant reproductive fitness through stomatal conductance, phenology/floral traits, and plant size (Figure 3). The strongest total effects on plant reproductive fitness came from plant size, followed by number of days plants were in flower, number of flowers produced, the date of peak flowering and stomatal conductance (Figure 4).

**Figure 3.**
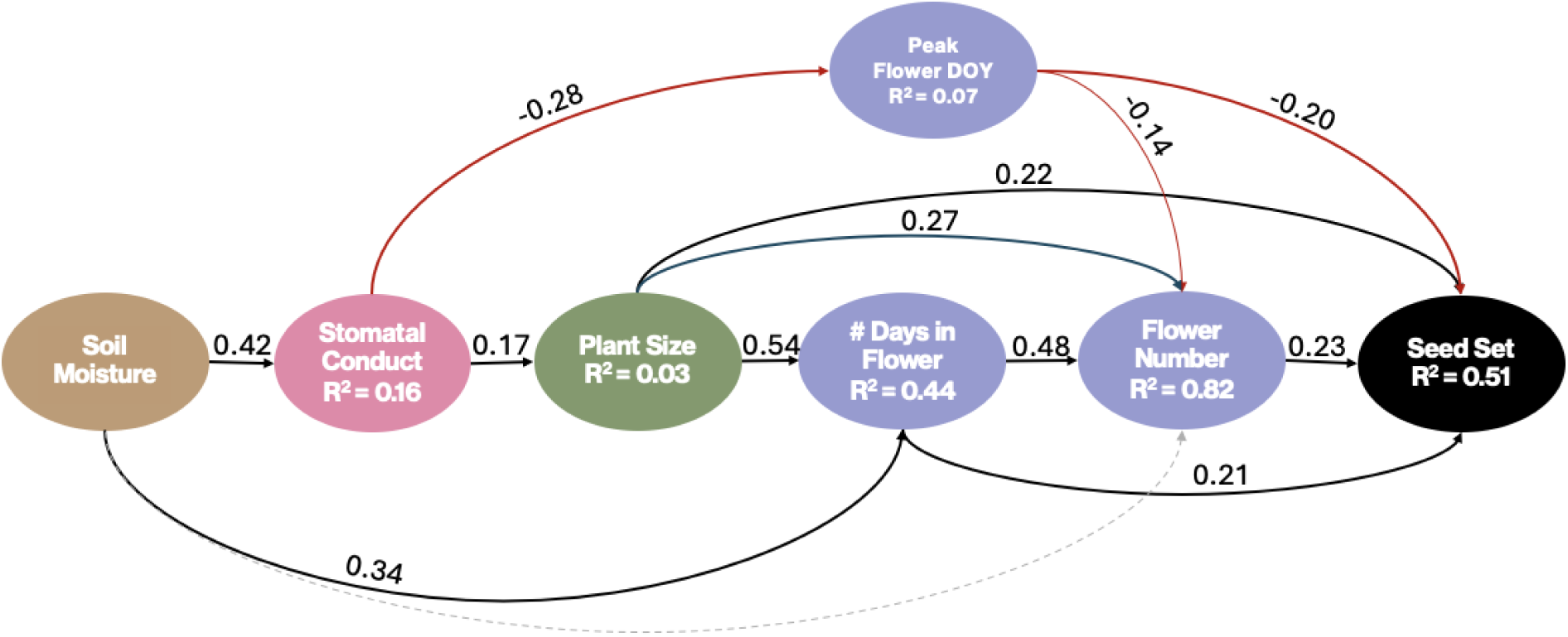
Path diagram showing the the relationship between soil moisture, stomotal conductance, reproductive metrics and seed set. Paths between variables included in the best-fitting piecewise structural equation models are shown (Fisher’s C = 14.568 with P value = 0.557 and on 16 degrees of freedom). Red paths indicate a negative relationship and marginally signifigant pathways are greyed out and dashed. Marginal R2 values are shown for each variable. Data are from 3 years with 60 *L. lewisii* individuals monitored per year.

**Figure 4.**
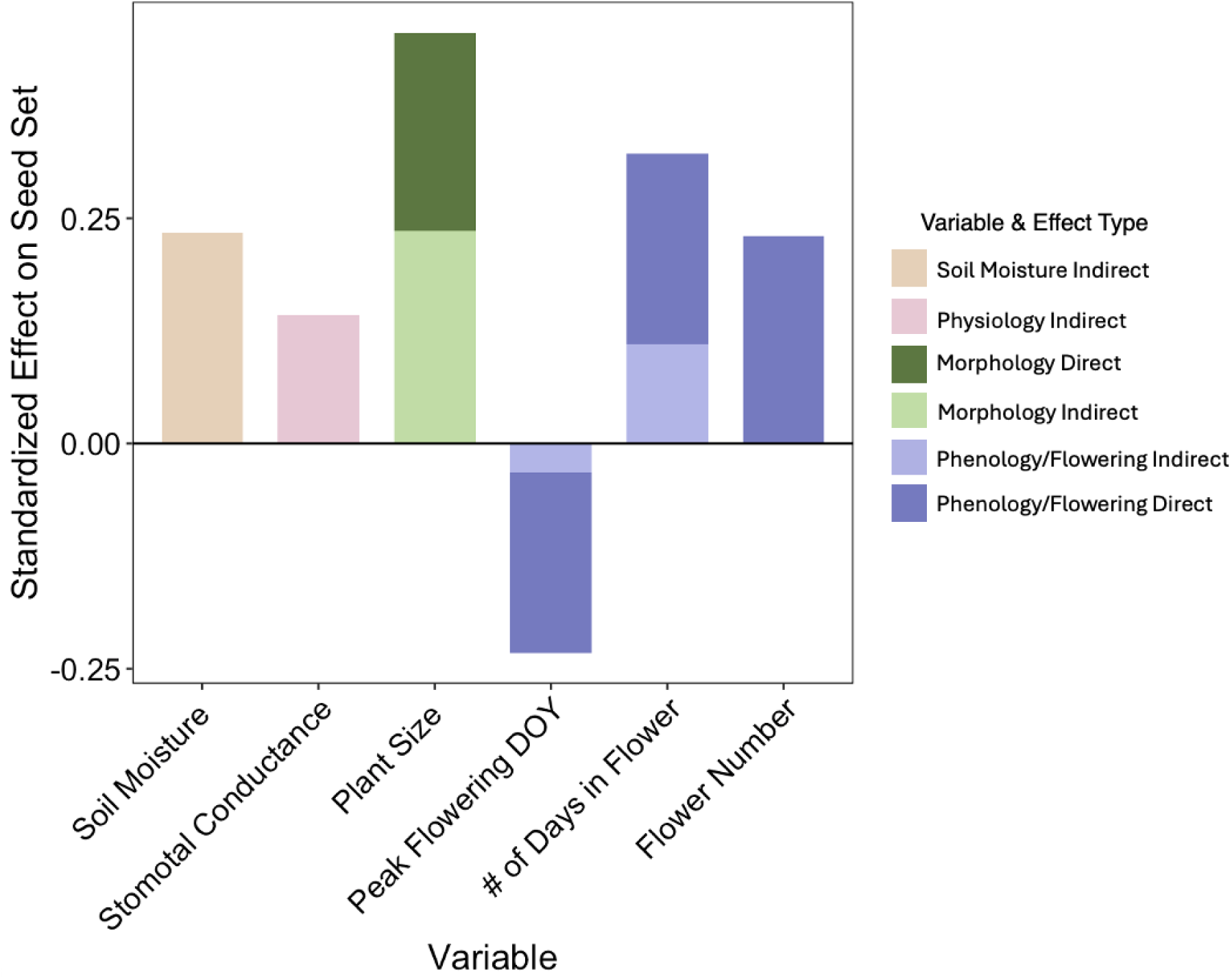
Standardized coefficients sourced from SEM to showcase the direct, indirect and total causal effects on seed set by all variables, colored by hypothesized mechanism (Phenology/Flowering, Physiology and Morphology).

Soil moisture had a strong and direct relationship with stomatal conductance, with reduced soil moisture resulting in lower stomatal conductance (Figure 3). There was no direct relationship between soil moisture and plant size; instead, plant size was indirectly impacted by soil moisture through its effect on stomatal conductance (Figure 3). The direction of this relationship suggests that lower stomatal conductance during flowering resulted in reduced plant size.

There were several direct and indirect effects of soil moisture that mediated phenological and flowering traits. Soil moisture directly affected flowering duration and only indirectly affected flower number and peak flowering date (Figure 3). Soil moisture had a moderate indirect relationship with peak flowering date mediated through stomatal conductance (Figure 3). The direction of this relationship suggested that lower stomatal conductance during the flowering period prompted later flowering. Soil moisture had a moderate direct relationship with the number of days *L. lewisii* plants produced new flowers (Figure 3). Plant size also had a direct relationship with the number of days plants were in flower (Figure 3). The direction of all these relationships suggested that lower soil moisture and stomatal conductance resulted in smaller plants that flower for fewer days. Soil moisture indirectly impacted flower number while plant size, number of days in flower and peak flowering date all directly affected floral number (Figure 3). The direction of these pathways suggested that larger plants that had an earlier peak flowering date and flowered for more days produced a greater number of flowers (Figure 3).

Soil moisture during flowering indirectly mediated seed set through its impacts on plant size, peak flowering date, number of days in flower and flower number (Figure 3). The direction of the paths suggested larger plants that flowered for longer and produced a greater number of flowers had higher seed set (Figure 3). The peak flowering date pathway suggests that plants that flowered earlier produced a greater number of seeds. Plant size had the largest total effect (0.46) on seed set of all the variables, with more than half of the total (0.24) due to its indirect effects on other variables that impacted seed set (Figure 4). All phenology/flowering variables had relatively strong total effects on seed set with the number of days in flower being strongest (0.32), followed by moderate and direct effect of flower number (0.26) and lastly by largely direct effect of peak flowering date (-0.23, negative due to earlier flowering resulting in greater seed set) (Figure 4). Stomatal conductance also had a weak and indirect total effect on seed set (0.14) which was due to its indirect effects on other variables that impacted seed set (Figure 4). Lastly, soil moisture itself had a moderate and indirect total effect on seed set (0.23) (Figure 4).

## DISCUSSION

Our analyses reveal multiple indirect pathways by which soil moisture impacts plant reproductive fitness, including alterations to floral traits, phenology, physiology and morphology. Our results suggest that *L. lewisii* was physiologically responding to lower water availability during flowering and that lower stomatal conductance had consequences for both size and reproduction (Lambrecht, 2013; Powers et al., 2022). Plant size had the strongest effect on seed set largely due to its many indirect effects on reproduction, emphasizing the importance of plant size in dictating plant reproductive fitness (de Jong et al., 1992). While plant processes such as reproduction, physiology and growth are often studied separately, our results show that all these processes are highly integrated in determining plant reproductive fitness.

The relationship between stomatal conductance and soil moisture highlights that *L. lewisii* was physiologically responding to water limitation by closing stomata, prioritizing water retention over carbon gain. Multiple plant processes were modulated via stomatal conductance, with lower conductance associated with smaller plants and delayed flowering. These results could indicate that carbon limitation was present due to extended closure of stomata (Ennahli and Earl, 2005; Powers et al., 2022). It is also possible that ABA, the plant hormone which results in stomatal closure, had its own effects on plant traits. Specifically, in other species, ABA has been shown to inhibit growth and delay flowering, so it is possible that low stomatal conductance and shorter plants are indicative of high ABA levels, rather than carbon limitation (Wilkinson and Davies, 2002; Conti et al., 2014). Our results are consistent with other work in which soil moisture mediates reproductive traits, such as floral size and nectar volume, through its effect on stomatal conductance (Lambrecht et al., 2011; Powers et al., 2022).

Low soil moisture prompted later flowering, which reduced seed set. A possible mechanism to explain this pathway is the effect of delayed phenology on pollination. Broadly, pollinators have been shown to have preferences for peak or earlier-flowering individuals (Elzinga et al., 2007). Additionally, delayed flowering results in *L. lewisii* flowering during the summer community-level peak in floral abundance, which might lead to greater competition for pollinators with co-flowering species (Pleasants, 1980; Sponsler et al., 2023). Later flowering also resulted in lower flower number, which presents a different potentially unknown mechanism by which phenology can impact plant fitness. Instead of impacting flower number through number of days in flower, peak flowering date directly modulates flower number. While this link between later flowering and reduced flower number has been seen in other subalpine plant species (Gallagher and Campbell, 2021), the mechanism behind it still requires further study.

While *L. lewisii* sacrificed elements of vegetative growth and reproduction during water limitation, it largely avoided mortality, even in extremely dry conditions (Table S3). In this way, *L. lewisii* followed a classic perennial water limitation mitigation strategy, prioritizing survival to future seasons over performance in a single season (Caruso, 2006; McDowell et al., 2008; Campbell and Wendlandt, 2013). The changes to *L. lewisii* reproduction are in line with the “drought tolerator” archetype, with lower soil moisture prompting a shorter flowering period and later peak flowering (Caruso, 2006; Castillioni et al., 2022). The effect on number of days in flower is likely due to the high water cost of open flowers. Plants with open flowers have higher rates of cuticular water loss, even with closed stomata, than a vegetative plant (Bourbia et al., 2020). Therefore, by reducing the number of days in flower, *L. lewisii* plants could effectively manage water loss during water limited conditions. However, reduced reproductive effort came at a cost to plant reproductive fitness.

Changes to plant reproduction under water limitation could have impacts beyond plant reproductive fitness. Pollinators rely on floral resources for survival and their own reproductive success, and if there were consistent reductions in plant reproduction, this could threaten pollinator populations (Roulston and Goodell, 2011; Ogilvie et al., 2017). This possibility is especially important to consider in ecosystems that are dominated by perennial plant species that are more likely to sacrifice elements of reproduction under stress to prioritize survival, such as the subalpine and alpine (Caruso 2006, McDowell et al. 2008, Campbell and Wendlandt 2013). Therefore, paired demographic assessments of perennial plant communities and their associated pollinator communities will be essential in understanding the impact of water limitation on the future of subalpine ecosystems.

## CONCLUSIONS

Although this study is limited by its scope of a single plant species, it provides important insights into the complex relationships between soil moisture and plant traits in an ecosystem that is actively responding to climate change (Ogilvie et al., 2017; Inouye et al., 2025). Soil moisture impacted plant reproductive fitness via a web of indirect pathways that wove together reproductive, physiological and morphological traits. The plethora of indirect pathways between soil moisture and seed set suggested that while soil moisture did not *directly* impact seed set, its impacts on other reproductive and vegetative traits still had large impacts on plant reproductive fitness. Instead of lack of water directly impacting reproductive fitness, the strategies that plants employ to survive water loss had a greater impact on seed set. Therefore, our results underline the importance of integrating multiple plant processes in the study of environmental change. By understanding the ecological mechanisms of plants, we can both better understand and predict the impacts of climate change on plant populations.

## AWKNOLEGMENTS

The authors thank all research assistants, students and graduate students who assisted with data collection and experimental maintenance during this project including K. Asselin, V. Delira, G. Kirschke, S. Tennenbaum, I. Rodelius, K. Dawdy, L. Caride, C. Searles, D. Simpson and K. Knauf. Special thanks to D. Campbell for providing rain out shelters for use. Additionally, the authors thank B. Sikes and J. Lefcheck for providing invaluable statistical advice and insights.

## Funding

The authors would also like to thank all funders of this work including: Botanical Society of America, Colorado Mountain Club, Rocky Mountain Biological Laboratory, Northwestern Plant Biology and Conservation Department, Alumnae of Northwestern University, Colorado Native Plant Society, American Philosophical Society and Sigma Xi.

## AUTHOR CONTRIBUTIONS

E.B.G performed project conception and led project management, data collection, data curation, formal analyses, data visualization and wrote the initial draft. A.M.I assisted with project conception and provided substantial contributions in the analyses and writing process. O.S.L. contributed significantly to data collection over multiple years. All authors contributed to the manuscript editing process.

## DATA AVAILABILITY STATEMENT

Data, metadata and code to produce all conducted analyses and visuals are archived at DRYAD (https://doi.org/10.5061/dryad.qfttdz0zb,http://datadryad.org/share/LINK_NOT_FOR_PUBLICATION/bwNtNEevEbWoeI2VOUXRHyVRyXiA8LbBLSzeebGWGY0).

## Notes

### Competing Interest Statement

The authors have declared no competing interest.

