## Appendix and Supplemental Figures S1 and Tables S1-S3 for "Soil moisture affects plant reproductive fitness via effects on physiology, morphology, and phenology"

### APPENDICES

#### *Soil Moisture Yearly Trends*

While soil moisture was highest during the pre-flowering period in 2023, the driest flowering and fruiting periods also occurred during that year due to an intense drought. In contrast, in 2022, a relatively dry pre-flowering period occurred but was followed by the wettest flowering period of all the years due to a heavy monsoon. Lastly, during 2024, an extremely dry pre-flowering period occurred and was followed by a variable moisture regime in the flowering period and the wettest fruiting period of all the years. Soil moisture was significantly different between years in both the pre-flowering and flowering periods and all fruiting periods except for the 2022 vs. 2024 comparison, which was marginally significant (Table 1).

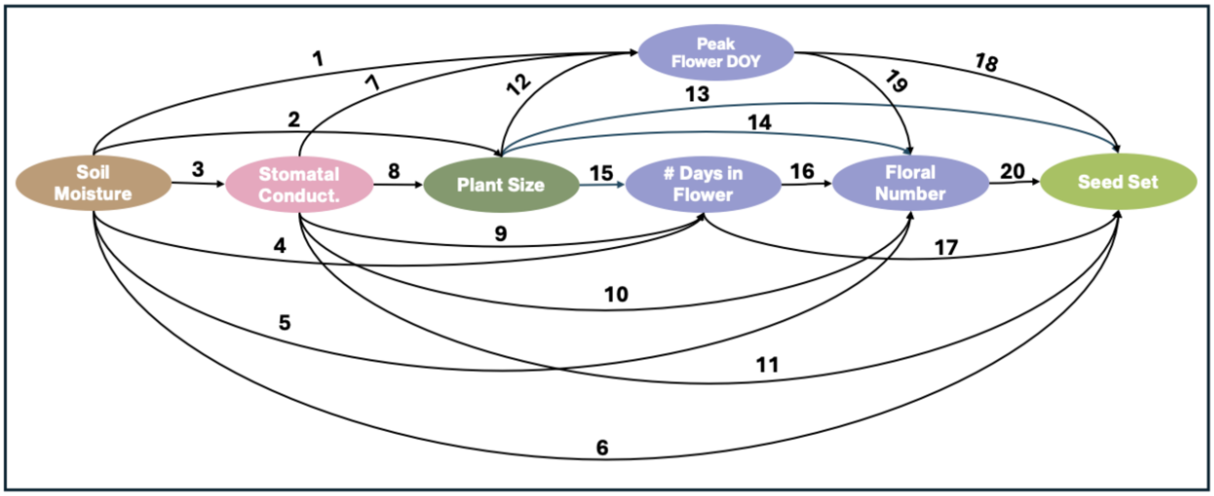


**Figure S1.** Full causal model is displayed with all possible biologically relevant pathways between soil moisture and seed set. Pathways are numbered to correspond with pathway justifications located in Table S1.

**Table S1.** All hypothesized pathways from full causal model (Figure S1) are listed here with citations to justify their inclusion as pathways.

| Path # | Predictor | Response | Pathway Justification |
| --- | --- | --- | --- |
| **1** | Soil Moisture | Peak Flower DOY | (Sparks and Carey 1995, Walker et al. 1995, Liu et al. 2022) |
| **2** | Soil Moisture | Plant Size | (Foulds 1978, Jonas et al. 2008, Claeys and Inzé 2013) |
| **3** | Soil Moisture | Stomotal Conduct. | (Schulze and Hall 1982, Turner 1991, Basu et al. 2016, Martin-StPaul et al. 2017) |
| **4** | Soil Moisture | # of Days in Flower | (Major 1980, Crimmins et al. 2013) |
| **5** | Soil Moisture | Floral Number | (Major 1980, Galen et al. 1999, Aragón et al. 2008, Muhl et al. 2013, Gallagher and Campbell 2017, Walter 2020, Kuppler and Kotowska 2021) |
| **6** | Soil Moisture | Seed Set | (Foulds 1978, Major 1980, Aragón et al. 2008, Gallagher and Campbell 2021) |
| **7** | Stomotal Conduct. | Peak Flower DOY | (Walker et al. 1995, Smith and Stitt 2007, Liu et al. 2022) |
| **8** | Stomotal Conduct. | Plant Size | (Smith and Stitt 2007, Inoue et al. 2021) |
| **9** | Stomotal Conduct. | # of Days in Flower | (Smith and Stitt 2007) |
| **10** | Stomotal Conduct. | Floral Number | (Mooney 1972, Aragón et al. 2008) |
| **11** | Stomotal Conduct. | Seed Set | (Mooney 1972, Aragón et al. 2008, Pang et al. 2017, Onyemaobi et al. 2021) |
| **12** | Plant Size | Peak Flower DOY | (O’Neil 1997, Bolmgren and D. Cowan 2008, Bustamante and Búrquez 2008) |
| **13** | Plant Size | Seed Set | (Klinkhamer et al. 1992, de Jong et al. 1992, Bonser and Aarssen 2009) |
| **14** | Plant Size | Floral Number | (Samson and Werk 1986, O’Neil 1997, Worley et al. 2000) |

| | | | |
| --- | --- | --- | --- |
| **15** | Plant Size | # of Days in Flower | (Samson and Werk 1986, Bolmgren and D. Cowan 2008) |
| **16** | # of Days in Flower | Floral Number | **(**Worley et al. 2000) *Unique pathway for L. Lewisii due to daily flowering stratgey |
| **17** | # of Days in Flower | Seed Set | (Sánchez et al. 2012, Lázaro et al. 2013) |
| **18** | Peak Flower DOY | Seed Set | (Campbell 1991, Bolmgren and D. Cowan 2008, Munguía-Rosas et al. 2011) |
| **19** | Peak Flower DOY | Floral Number | (Worley et al. 2000, Gallagher and Campbell 2021) |
| **20** | Floral Number | Seed Set | (Campbell 1991, Robertson and MacNair 1995, Lázaro et al. 2013) |

**Table S2.** Measured traits are shown with the category their trait category, the distribution of the data as well as the model type that was used for that trait in the piecewise SEM.

| Traits | Trait Category | Data Type | Distribution | Model Type & Error |
| --- | --- | --- | --- | --- |
| Leaf Size (mm) | Morphology/Growth | Continuous | Normal | LMM, Gaussian |
| Stalk Number (#) | Morphology/Growth | Count | Over-Dispersed | GLMM, Negative Binomial |
| Stalk Height (cm) | Morphology/Growth | Continuous | Normal | LMM, Gaussian |
| Stomatal Conductance (mmol $m^{-2}$ $s^{-1}$) | Physiology | Continuous | Normal | LMM, Gaussian |
| Peak Flowering Date (DOY) | Flowering/Phenology | Continuous | Normal | LMM, Gaussian |
| Number of Days in Flower (days) | Flowering/Phenology | Count | Normal | LMM, Gaussian |
| Flower Number (#) | Flowering/Phenology | Count | Over-Dispersed | GLMM, Negative Binomial |
| Flower Size (mm) | Flowering/Phenology | Continuous | Normal | LMM, Gaussian |
| Survival (Y or N) | Fitness | Binary | NA | GLMM, Binomial |
| Fruit Number (#) | Fitness | Count | Over-Dispersed | GLMM, Negative Binomial |
| Average Number of Seed Per Fruit (#) | Fitness | Continuous | Normal | LMM, Gaussian |
| Seed Set (#) | Fitness | Count | Over-Dispersed | GLMM, Negative Binomial |

**Table S3.** Survival percentages of monitored individuals from each treatment and year pairing are reported. Survival was monitored from the beginning of the growth season in said year to the beginning of the growth season in the following year, for example for the 2022 metrics that plant was living in May of 2022 and still living in May of 2023.

| Year | Treatment | % Survival |
| --- | --- | --- |
| 2022 | Control | **73.7%** |
| | Exclusion | **100%** |
| 2023 | Control | **78.57%** |
| | Exclusion | **96.96%** |
